# Expanding protein language models beyond natural sequences improves single-sequence structure prediction

**DOI:** 10.64898/2026.12.04.771313

**Authors:** Min Su Yoon, Minkyung Baek

## Abstract

Predicting a protein’s structure from its sequence remains difficult when few related sequences are known. Proteins with very different sequences can share a fold, but natural sequence databases capture only part of this variation. We asked whether designing additional sequences on known backbones could help a model recognize known folds in natural proteins. We designed sequences on representative CATH domain backbones and mixed them with natural sequences to fine-tune ESM-2, the language model in ESMFold. The resulting predictor, ESMPrime, recovered the fold for 85 of 640 proteins that ESMFold had predicted poorly, including 33 structures released after the CATH cutoff. These rescued proteins had few natural homologs, whereas the designs substantially expanded their sequence coverage; in contrast, the designs added little coverage for targets that did not improve. We also fine-tuned the language model in ESMFold2, which had been pretrained on a larger collection of natural sequences. The resulting ESMFold2-Prime rescued 186 targets, including 55 that met the rescue criterion only after designed sequence adaptation. These findings show that known structures can guide the design of training sequences that help language models recognize folds even where natural sequence data are sparse.

## Introduction

Proteins with markedly different amino acid sequences can adopt closely similar folds. Large-scale surveys of predicted protein structures have found that known folds recur across diverse organisms and environments^1–3^, but a representative structure alone does not reveal the range of sequences that can adopt the same fold. This distinction matters for ESMFold, which predicts structure from representations learned by a protein language model^4^. Accurate structure prediction remains challenging for ESMFold when a target has few detectable sequence homologs^5,6^. Even when a related backbone is known, the natural sequences available during training may provide too few examples for the model to recognize the fold in a particular query. This observation suggests that known structures could be used to supply additional sequence examples during training, helping the model recognize the same fold in other proteins.

Given a protein backbone, sequence design models can generate diverse amino acid sequences predicted to be compatible with its geometry^7–9^. Some designed proteins retain the activity of distant natural homologs, and experimentally determined structures have confirmed the expected fold in individual designs^10,11^. These findings suggest that known structures can be used to sample sequence variants that are poorly represented in natural sequence databases. Previous structure prediction studies began with a candidate structure for a particular target and used sequences designed on that structure as an alignment to guide the prediction for that same target^12,13^. Designs can also be used during training. The Dayhoff Atlas used designed sequences as training data, sampling from computationally generated backbones to train protein language models for protein generation^14^. In contrast, here we asked whether expanding sequence coverage around known folds could help a model recognize those folds in natural proteins.

We designed sequences on representative CATH domains^15^ and combined them with natural sequences to train an adapter for the ESM-2 protein language model. The resulting predictor, ESMPrime, uses the same model weights for every query and predicts structures from a single sequence without a target-specific alignment or test-time training^16^. We retained the original ESMFold folding network so that we could test whether adapting the language model alone was sufficient to recover folds that ESMFold had missed. We further show that this strategy generalizes to the newer ESMFold2 architecture^17^, recovering additional folds that were missed despite larger natural-sequence pretraining.

## Results

### Designed sequence fine-tuning improves difficult single-sequence structure prediction

For each CATH backbone, we generated 1,024 sequences with LigandMPNN^9^. To vary how much of the native sequence each design could retain, we selected 25%, 50%, 75% or 100% of positions for redesign, generating equal numbers at each level. We clustered the resulting sequences, mixed them with sequences from UniRef50^18^ and trained a low-rank adapter^19^ for ESM-2^4^ to recover masked amino acids. Backbone coordinates determined which sequences were generated. At prediction time, the only input was the natural target sequence, and the pretrained folding trunk and structure module retained their original weights (Fig. 1a).

**Figure 1.**
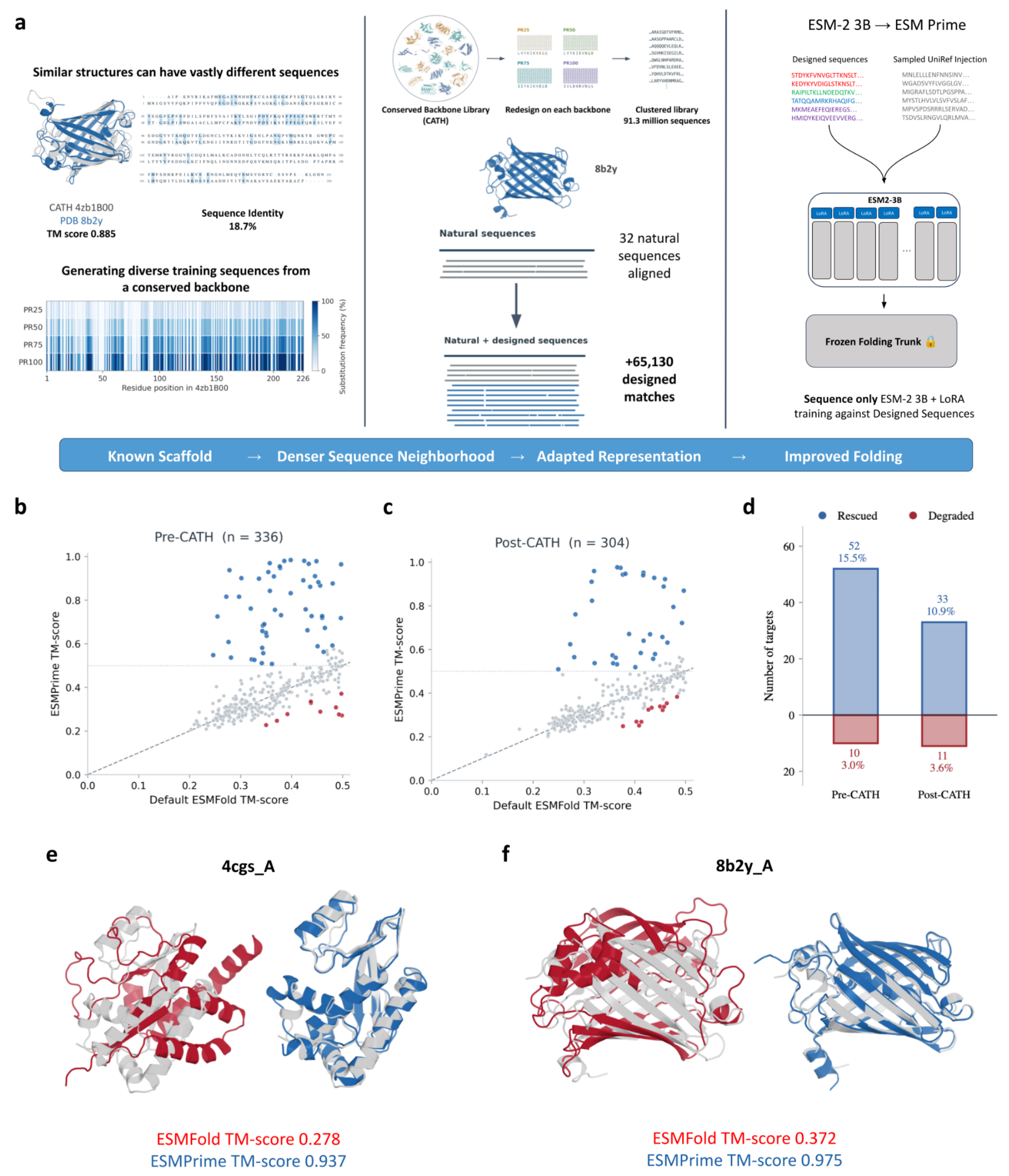
Fine-tuning on designed sequences improves single-sequence structure prediction of difficult targets. **a**, Overview of ESMPrime, which leverages sequences designed on known backbones to expand sequence coverage during training. **Left**, PDB 8B2Y exemplifies a protein sharing a fold with a CATH domain (4zb1B00) despite low sequence identity; the heatmap shows per-residue substitution frequencies for LigandMPNN designs on this domain with 25%, 50%, 75%, or 100% of positions redesigned. **Middle**, Sequences designed across CATH backbones were clustered into a training library; alignments for 8B2Y illustrate how designed sequences supplement natural homologs. **Right**, Designed sequences were mixed with UniRef50 sequences to train low-rank adapters in ESM-2 3B via masked amino acid prediction. At inference, ESMPrime takes only the natural target sequence and retains the frozen, pretrained ESMFold folding trunk. **b,c**, ESMPrime versus baseline ESMFold TM-scores for EF-Low640 targets (all baseline TM-scores < 0.5), split by release before (**b**, pre-CATH, n=336) or after (**c**, post-CATH, n=304) the CATH v4.3.0 cutoff date. The dashed diagonal marks equal TM-scores, and the dotted horizontal line marks an ESMPrime TM-score of 0.5. Points are colored by outcome: rescued (blue; ΔTM-score>0.1 and final TM-score > 0.5), degraded (red; ΔTM-score<−0.1), and little or no change (gray). **d**, Counts and within-group percentages of rescued and degraded targets across both splits. **e,f**, Predicted structures for 4CGS chain A (**e**) and 8B2Y chain A (**f**) from baseline ESMFold (red, left) and ESMPrime (blue, right), each superposed on the experimental structure (gray).

We assembled EF-Low640, a benchmark of 640 sequence-clustered globular protein targets, curated from RCSB PDB^20^, for which the original ESMFold^4^ predictions had TM-scores^21^ below 0.5. We evaluated ESMPrime on this benchmark set. ESMPrime increased the TM-score by more than 0.1 for 94 targets (14.7%). Of these, 85 also reached a final TM-score above 0.5 and met our definition of rescue (13.3% of all targets). The TM-score decreased by more than 0.1 for 21 targets (3.3%). Rescue was more frequent among targets released before CATH v4.3.0^15^ (pre-CATH; 52 of 336, 15.5%), but it was also observed among targets released afterward (post-CATH; 33 of 304, 10.9%) (Fig. 1b-d).

Individual targets from both release periods showed substantial recovery of the experimental fold. For the pre-CATH target 4CGS chain A (Fig. 1e), baseline ESMFold misplaced the helices relative to the β-sheet. ESMPrime recovered their experimental arrangement, raising the TM-score from 0.278 to 0.937. For the post-CATH target 8B2Y chain A (Fig. 1f), ESMPrime recovered the arrangement of β-strands that was poorly captured by baseline ESMFold, raising the TM-score from 0.372 to 0.975.

The higher rescue rate in the pre-CATH group is consistent with the possibility that some of these PDB entries contributed domains directly to the design library. The 33 post-CATH rescues show that recovery was possible even when the target entry itself was unavailable at the CATH cutoff. A related scaffold could nevertheless have been present in CATH, and sequences designed on that scaffold could have provided training examples similar to the target. We therefore examined these relationships directly. Across rescued targets, targets with little or no change, and degraded targets, we compared the sequence support available from natural proteins, the additional support supplied by the designs, and the similarity of each target to the CATH domains used for design.

### Designed sequence coverage is associated with target improvement

To assess natural sequence support, we searched the natural component of the training-sequence database with MMseqs2^22^ and compared effective sequence counts (Neff)^23^ across four groups (Fig. 2a). For 200 targets that baseline ESMFold predicted well (TM-score >0.7), median Neff was 212.9. Among baseline failures, the medians were 7.0 for the rescued targets, 13.0 for the targets with little or no change, and 19.0 for the degraded targets. All three groups of baseline failures had lower median natural Neff than the well-predicted group.

**Figure 2.**
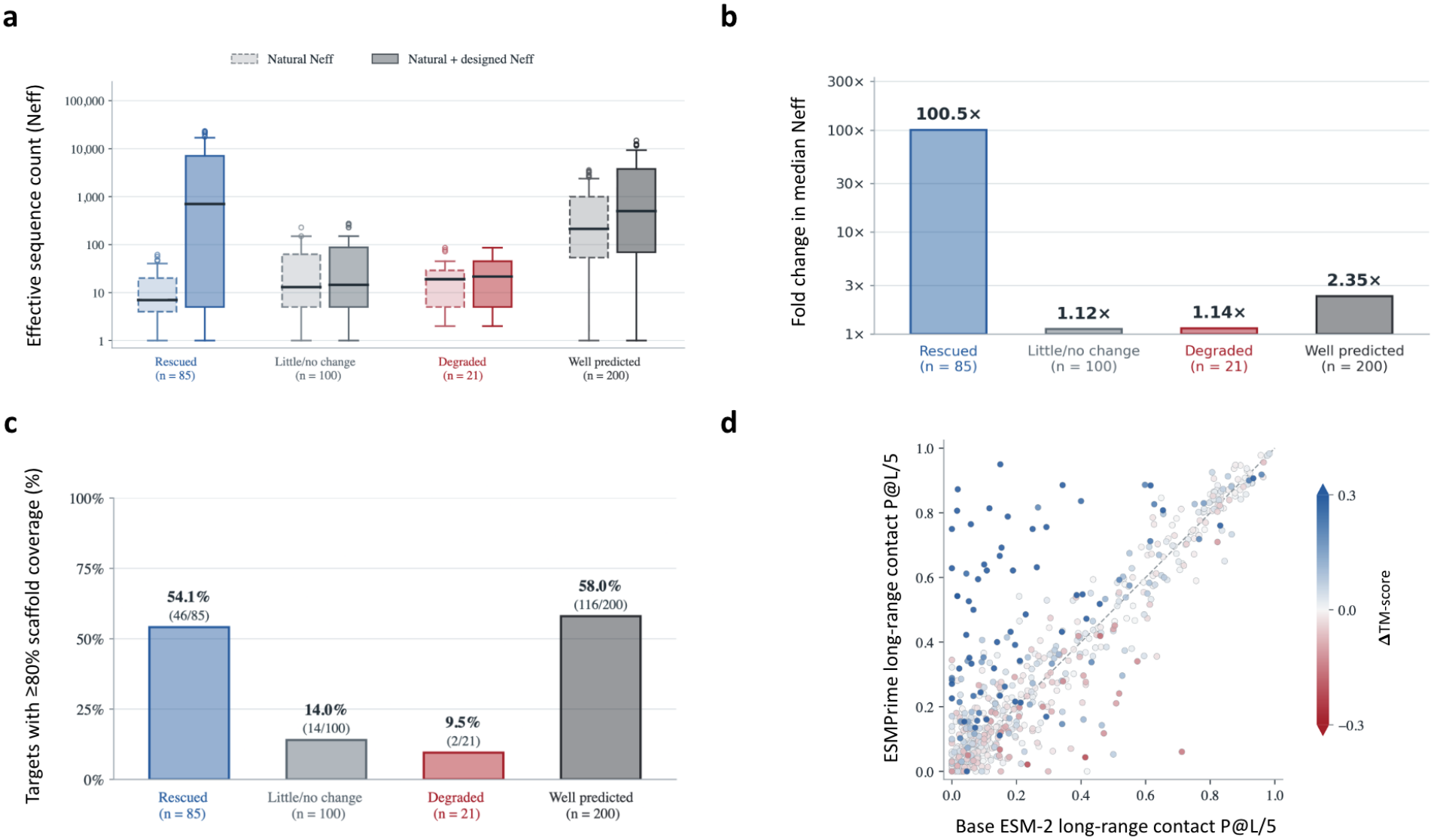
Fold recovery is associated with increased sequence coverage from designed sequences. **a**, Effective sequence counts (Neff) for alignments to UniRef50 alone (dashed boxes) or to UniRef50 combined with the CATH design library (solid boxes), shown on a logarithmic scale. Groups comprise all rescued targets (n=85), a random sample of targets with little or no change (n=100), and all degraded targets (n=21) from EF-Low640, alongside length-matched controls well predicted by baseline ESMFold (TM-score > 0.7, n=200). Center lines denote medians, box limits indicate the interquartile range (IQR). **b**, Fold change in median Neff upon adding designed sequences, calculated as the ratio of combined to natural median Neff for each group (1× indicates no change). **c**, Percentage of targets with ≥80% sequence coverage by CATH design backbones, computed as the union of residues aligned across domains with a domain-normalized TM-score ≥ 0.5. Bar labels show the percentage and count of targets meeting this threshold. **d**, Precision of the top L/5 predicted long-range contacts (P@L/5, where L is target sequence length), evaluated using the same fixed contact regressor on baseline ESM-2 and ESMPrime. Each point represents one target; points above the dashed diagonal indicate higher contact precision after adaptation. Color denotes the change in folding TM-score (ΔTM-score; ESMPrime minus baseline ESMFold), with blue indicating increases and red indicating decreases.

Including the designed sequences changed this comparison. The rescued group reached a median combined Neff of 703.3, exceeding even the well-predicted group (499.5), whereas the little-or-no-change and degraded groups reached medians of 14.5 and 21.6, respectively (Fig. 2a). To compare the relative increase in sequence support across groups, we divided the median combined Neff by the median natural Neff within each group (Fig. 2b). The resulting ratio was 100.5 in the rescued group while it was 1.12 in the little-or-no-change group, and 1.14 in the degraded group. Thus, the rescued targets began with natural sequence support comparable to that of the other baseline failures but showed a much larger gain when designs were included.

Because the designs were generated on CATH backbones, we next asked how much of each target’s experimental structure was represented by the CATH backbones used for design. We aligned target domains to these backbones and measured the fraction of the full target sequence covered by the combined alignments, retaining matches with a domain-normalized TM-score ≥0.5. The alignments covered at least 80% of the target in 46 of 85 rescued proteins (54.1%), compared with 14 of 100 sampled proteins with little or no change (14.0%) and 2 of 21 degraded proteins (9.5%) (Fig. 2c). Among baseline failures, extensive scaffold coverage was thus more common in the rescued group. An exploratory analysis of secondary-structure composition also showed larger TM-score gains in some bins with high β-strand content and low α-helix content. This was not explained by β-strand architectures being biased within our training set, which closely follows the original CATH trends (Extended Data Fig. 1).

The sequence and scaffold comparisons describe the training examples available to the encoder. To test whether adaptation also changed the structural information recoverable from its representations, we applied the original ESM-2 attention-based contact regressor^4,24^ before and after adaptation, keeping its weights fixed. Some targets with large gains in folding TM-score also showed higher precision among their top L/5 predicted long-range contacts (Fig. 2d). For these targets, the change in the encoder was detectable in both contact predictions and structures produced by the unchanged folding trunk. These changes in the encoder representations also extended to zero-shot mutation-effect prediction. Across 217 ProteinGym^25^ substitution assays, the aggregate Spearman correlation rose from 0.407 to 0.434, and the correlation for stability assays rose from 0.509 to 0.594 (Extended Data Table 1).

### Structural information in target-conditioned design ensembles

Among targets that baseline ESMFold predicted poorly, the shared design library added substantially more sequence support for rescued targets than for those whose predictions changed little or deteriorated. The CATH backbones used for design, however, varied in how closely they matched each target. To examine what a design ensemble could provide when the backbone matched exactly, we generated sequences on each target’s own experimental structure using the same four redesign levels as in the shared library. We first asked how well baseline ESMFold could recover that structure from an individual design. Across 100 monomers sampled from the EF-Low640 set, we folded 16 designs per target and compared each prediction with the backbone used for design. At every redesign level, the median TM-score was below 0.5 (Fig. 3a).

**Figure 3.**
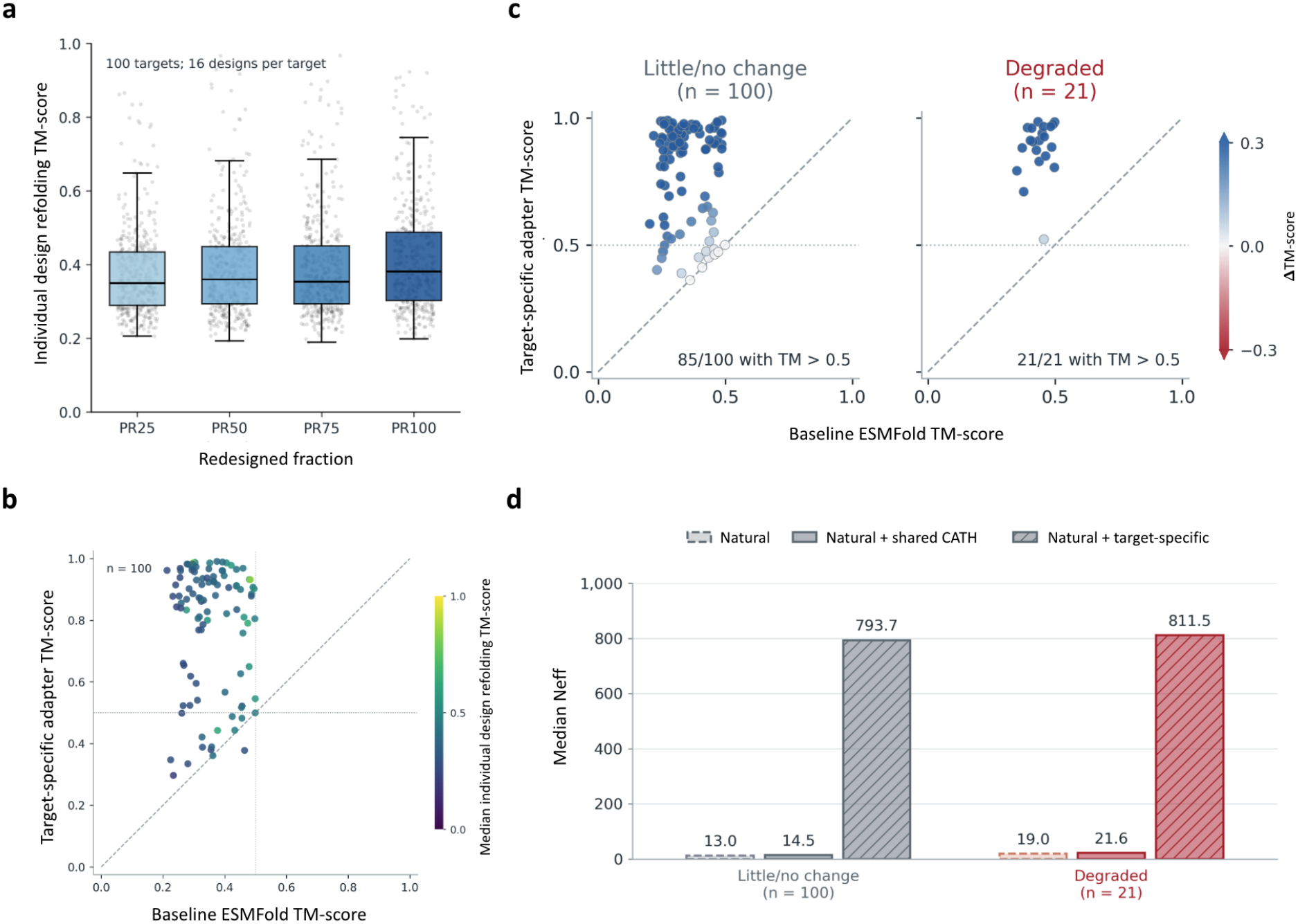
Target-conditioned design ensembles provide structural information even when individual designs refold poorly. **a**, Baseline ESMFold refolding accuracy of individual sequences designed on each target’s experimental backbone across four redesign levels (25%, 50%, 75%, and 100% of positions redesigned; n=100 monomers sampled from EF-Low640, 16 designs per target per level). Center lines denote medians, box limits indicate the interquartile range (IQR), and gray points show individual designs. **b**, Native-sequence folding TM-scores after target-specific adaptation versus baseline ESMFold for the same 100 monomers. For each target, a separate ESM-2 adapter was trained on 1,024 sequences designed on its experimental backbone before folding the native sequence with the frozen ESMFold trunk. The dashed diagonal marks equal TM-scores, dotted lines mark a TM-score of 0.5, and color denotes the median baseline ESMFold refolding TM-score of the target’s individual designs. **c**, Target-specific adapter versus baseline ESMFold TM-scores for the sampled targets showing little or no change (n=100, left) and all targets that degraded (n=21, right) under the shared CATH adapter. Dashed diagonals mark equal TM-scores, dotted horizontal lines mark a TM-score of 0.5, and color denotes ΔTM-score (target-specific minus baseline). **d**, Median effective sequence count (Neff) for alignments to UniRef50 alone (natural), UniRef50 combined with the shared CATH design library (natural + shared CATH), or UniRef50 combined with target-specific designs (natural + target-specific) in the same two groups as in **c**.

We next asked whether the ensemble could inform a prediction for the original target sequence. For each of the same 100 backbones, we trained a separate ESM-2 adapter on 1,024 designed sequences, then folded the original sequence with the unchanged ESMFold folding trunk. Several targets with baseline TM-scores below 0.5 reached scores above 0.9 after target-specific adaptation, including cases in which the individual designs had low median refolding scores (Fig. 3b). Thus, an ensemble could supply useful training information about its conditioning backbone even when baseline ESMFold recovered that backbone poorly from the individual designs.

We then returned to the two groups for which the shared library had added the least sequence support. With the target-specific adapters, 85 of the 100 sampled targets that had shown little or no change under the shared adapter reached a final TM-score above 0.5, as did all 21 previously degraded targets (Fig. 3c). The target-specific designs also provided greater sequence support in both groups. In the little-or-no-change sample, median Neff was 14.5 when the natural sequences were combined with the shared CATH designs and 793.7 when they were combined with the target-specific designs. The corresponding medians in the degraded group were 21.6 and 811.5 (Fig. 3d). These comparisons confirm that designing on the target backbone increased sequence support in the two groups. The folding results reflect both the choice of backbone and the use of a separate adapter for each target.

Across all 640 baseline failures, target-specific adapters generally yielded higher TM-scores than the shared adapter (Extended Data Fig. 1a,b). A related dimer experiment extended the comparison to the relative placement of two chains. Adaptation on paired sequences designed on the native complex brought more targets above the docking accuracy threshold than adaptation on the wild-type pair alone (Extended Data Fig. 1c-f). Having established the structural signal provided by ensembles designed on individual target structures, we next asked which components of the shared training library contributed to recovery across targets.

### Effects of training data composition on ESMPrime performance

Having established that designed sequence density influences how much structural signal the global model can recover, we next examined which components of the current ESMPrime training recipe make that signal accessible while maintaining the existing capabilities of the language model. We first assessed the contributions of partial redesign and UniRef50 mixing, then examined how rescue frequency varied with the number of designs generated per backbone.

With UniRef50 mixing retained, restricting the design set to PR100 (no PR bridge), in which every position was eligible for redesign, reduced the rescue count from 85 to 68 while leaving the degradation count unchanged at 21 (Fig. 4a). Including partial redesigns thus yielded 17 more rescues in aggregate. This result is consistent with the interpretation of partially redesigned sequences providing intermediate points between the natural and fully redesigned sequence distribution. By presenting scaffold-conditioned information at multiple distances from the natural sequence, the PR bridge may make the shared structural signal easier for the language model to identify and integrate.

**Figure 4.**
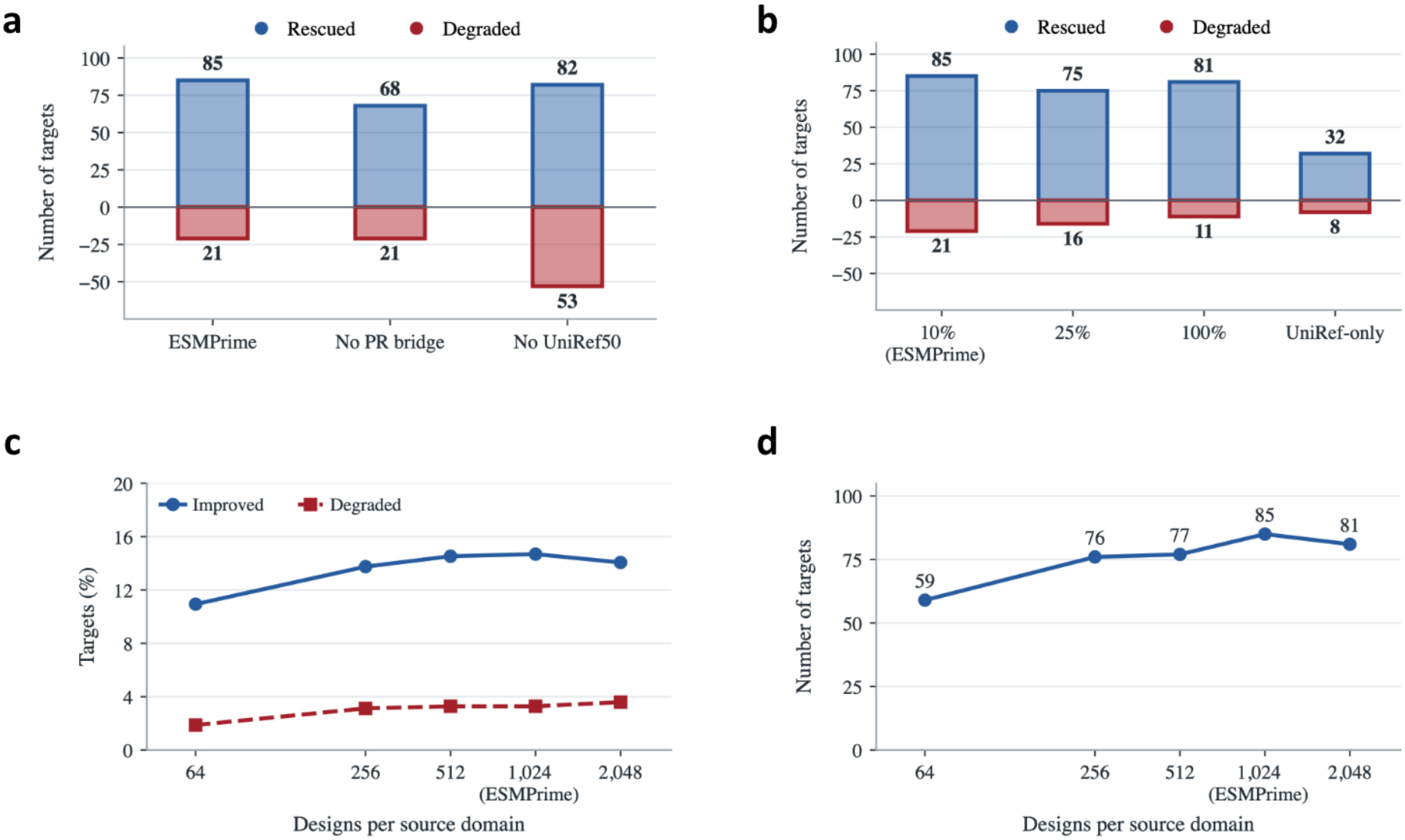
Effects of partial redesign, UniRef50 mixing, and design count on ESMPrime performance. **a**, Number of rescued (blue, upward) and degraded (red, downward) targets in EF-Low640 across training ablations: full ESMPrime, restricting designs to 100% redesign only (no PR bridge), and omitting UniRef50 sequences (no UniRef50). **b**, Number of rescued and degraded targets across varying UniRef50 mixing ratios (10% [ESMPrime], 25%, and 100% relative to designed sequences) and fine-tuning on UniRef50 alone (UniRef50 only). **c**, Percentage of EF-Low640 targets that improved (ΔTM-score>0.1, blue solid line) or degraded (ΔTM-score<−0.1, red dashed line) as a function of the number of designs generated per CATH source domain (64 to 2,048; 1,024 corresponds to ESMPrime). **d**, Number of rescued targets (ΔTM-score>0.1 and final TM-score > 0.5) across the same design allocations per source domain.

On the other hand, removing UniRef50 while retaining all four redesign levels had a different effect. It maintained or slightly decreased the number of rescued targets from 85 to 82, but drastically increased the number of degraded targets from 21 to 53. This indicates that natural sequences primarily anchor fine-tuning to the pretrained sequence distribution and protects existing model capabilities while the model learns from designed sequences. We hypothesize that it may also reduce sensitivity to heterogeneous or imperfectly designed examples, although the current ablation does not distinguish this possibility from general protection against catastrophic forgetting. Further analysis of fine-tuning with varying ratios of UniRef50 injections shows the number of degraded targets decreasing monotonically as the share of natural sequences increases while the number of rescued targets stays roughly the same (Fig. 4b). Further fine-tuning on UniRef50-only also rescued 32 targets, which could be from the increased parameter count with the introduction of LoRA weights, or could be an indication of undertraining of the ESM-2 model with respect to structure prediction.

Finally, we varied the number of designs generated per source domain. Increasing the allocation from 64 to 1,024 raised the fraction of targets that improved by more than 0.1 TM-score from 10.9% to 14.7%. At 2,048 designs, this fraction was 14.1%. Fewer than 4% of targets degraded at each allocation tested (Fig. 4c). Applying the additional rescue criterion of a final TM-score above 0.5 gave 59, 76, 77, 85 and 81 rescues at 64, 256, 512, 1,024 and 2,048 designs per domain, respectively (Fig. 4d). Under this schedule, doubling the allocation beyond 1,024 designs per domain produced no further gain in rescue count, suggesting diminishing returns from additional sampling around the same CATH backbones under a fixed adapter capacity.

### Comparison of ESMPrime with test-time training and extension to ESMFold2

On EF-Low640, including partial redesigns increased the number of rescues, while mixing natural sequences with the designs limited the number of degradations. To assess how ESMPrime performs in general single-sequence prediction, we ran both ESMFold and ESMPrime on 809 CAMEO^26^ monomer targets. Unlike EF-Low640, these targets were evaluated regardless of how well the original ESMFold predicted them. Using ESMPrime for every target yielded 11 rescues (ΔTM > 0.1 and final TM-score > 0.5) and 13 degradations (ΔTM < −0.1) relative to ESMFold (Fig. 5a, top). We then asked whether model confidence could help identify which prediction to use for each target. Selection by pLDDT retained all 11 rescues and reduced the number of degradations from 13 to one (Fig. 5a, bottom).

**Figure 5.**
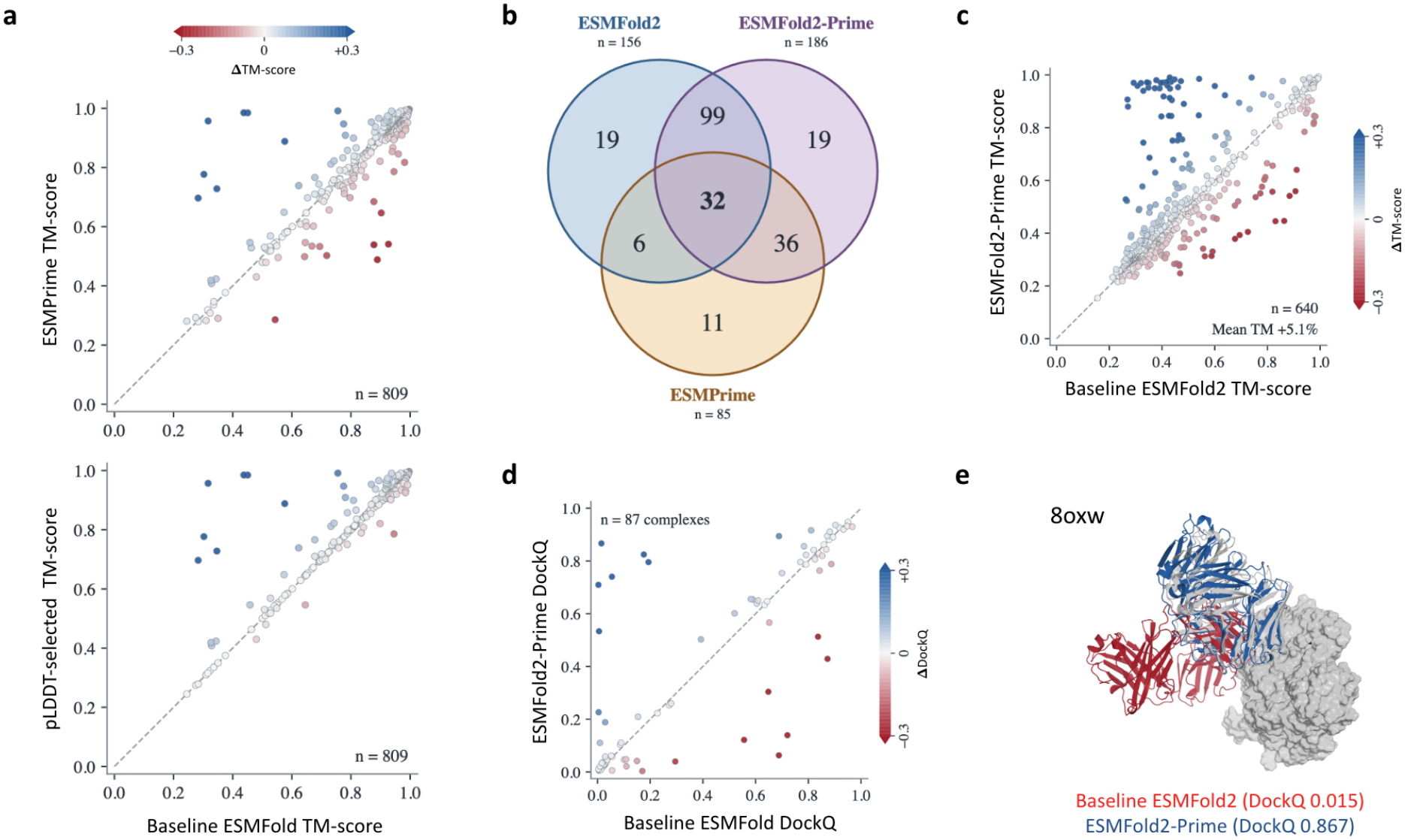
Generalization of ESMPrime to CAMEO, ESMFold2, and antibody–antigen complexes. **a**, Performance on 809 CAMEO monomer targets comparing ESMPrime directly against baseline ESMFold (top) and selecting between the two predictions by pLDDT (bottom). Dashed diagonals mark equal TM-scores, and color denotes ΔTM-score relative to baseline ESMFold. **b**, Overlap of EF-Low640 targets rescued (ΔTM-score>0.1 and final TM-score > 0.5 relative to baseline ESMFold) by baseline ESMFold2 (n=156), ESMPrime (n=85), and ESMFold2-Prime (n=186). **c**, ESMFold2-Prime versus baseline ESMFold2 TM-scores across all 640 EF-Low640 targets, colored by ΔTM-score relative to baseline ESMFold2. **d**, DockQ scores of ESMFold2-Prime versus baseline ESMFold2 on 87 FoldBench antibody-antigen complexes, colored by ΔDockQ. **e**, Predicted structures of the 8OXW antibody-antigen complex from baseline ESMFold2 (red, DockQ = 0.015) and ESMFold2-Prime (blue, DockQ = 0.867), superposed on the experimental structure (gray) via the antigen chain (surface).

In the CAMEO analysis, the same ESMPrime model was used for every target, with pLDDT used to select between predictions. ProteinTTT offers a different way to adapt a protein language model: it updates the model on each query sequence before structure prediction. We compared the two approaches on EF-Low640, where the original ESMFold predicted all targets poorly. Starting from the original ESMFold, 10 steps of ProteinTTT raised the mean TM-score from 0.3594 to 0.4025, close to the mean of 0.4077 for ESMPrime. The similar averages concealed substantial differences on individual targets, with some predicted more accurately by ESMPrime and others by ProteinTTT. When applied to ESMPrime, 10 steps of ProteinTTT raised the mean TM-score to 0.4149 (Extended Data Fig. 3).

Both approaches improved mean prediction accuracy within the original ESM-2-based folding system. To examine whether the approach extended to a newer folding system, we returned to EF-Low640 for two comparisons on the same 640 targets. We first asked whether pretrained ESMFold2, which combines the ESMC^17^ language model with a newer folding architecture, could already recover the folds rescued by ESMPrime. We then asked whether adapting ESMC on the same design library could further improve ESMFold2 predictions. Using the original ESMFold as the common reference for rescue, default ESMFold2 rescued 156 targets and ESMPrime rescued 85. The two models shared 38 rescues, leaving 47 targets that met the rescue criterion with ESMPrime but fell short of it with default ESMFold2 (Fig. 5b).

We adapted the ESMC encoder on the same mixture of designed and natural sequences while retaining the pretrained ESMFold2 folding components. The resulting model, ESMFold2-Prime, rescued 186 targets relative to the original ESMFold, including 30 of the 47 targets previously rescued by ESMPrime alone (Fig. 5b). Comparing ESMFold2-Prime directly with its own baseline showed how adaptation changed prediction accuracy across the full set: TM-scores increased for some targets and decreased for others (Fig. 5c). Thus, the newer pretrained system recovered more original ESMFold failures overall, yet designed-sequence adaptation still improved predictions for a subset of targets it had missed.

Finally, we asked whether adaptation on sequences designed from individual domain backbones could also affect how ESMFold2 placed two protein chains relative to one another. In the target-specific dimer experiments, each native assembly supplied the geometry for paired sequence design (Extended Data Fig. 2c-f). Here, we applied the shared ESMFold2-Prime adapter directly to 87 FoldBench^27^ antibody-antigen complexes without designing sequences on the target interfaces. Seven complexes gained at least 0.25 in DockQ^28^ over default ESMFold2 (Fig. 5d). Across seven antibody-antigen complexes (Fig. 5d) with large DockQ gains (ΔdockQ ≥ 0.25), the median changes in antibody- and antigen-chain lDDT were only +0.0054 and +0.0055, respectively. In contrast, the median native-contact fraction increased by 0.868 and interface RMSD improved by 14.4 Å. For 8OXW, superposition on the antigen showed that ESMFold2-Prime placed the antibody closer to its experimental binding position, raising DockQ from 0.015 to 0.867 (Fig. 5e). In these cases, the recovery of native binding poses with little change in chain-level accuracy raises the possibility that some interaction patterns learned from domain-derived sequences are also useful at protein interfaces.

## Discussion

Proteins with very different sequences can adopt the same fold, but for many folds, the natural sequences available during training capture only a small fraction of that variation. By fine-tuning a protein language model on sequences designed from known backbones, we enabled ESMFold to recover natural folds that it had previously predicted poorly. This recovery kept the folding network fixed and used only the target sequence at inference, showing that a known structure can help a language model recognize a fold simply by supplying additional sequence examples during training.

The target-specific experiments show why it matters that one backbone can supply many such examples. For some targets, baseline ESMFold recovered the backbone poorly from most of the individual designs we tested. However, after the language model was trained on an ensemble designed on that same backbone, ESMFold accurately predicted the structure of the natural target. Different designs may preserve some of the same relationships between residues, making those relationships easier to learn across the ensemble. The practical implication is that the refolding scores of individual designs are an incomplete guide to the value of the set as training data.

In the target-specific experiments, we chose the backbone for each target. In the shared library, the designs came from CATH domains, and some targets had closer relatives in the library than others. This difference helps explain the pattern of recovery. The rescued targets had about as little natural sequence support as the other difficult targets, but they gained far more effective sequences when the designs were included. Related CATH domains also covered most of the target structure more often in the rescued group. Partial redesign offers a link between these observations. When a CATH domain is related to a target, retaining part of its sequence allows the designs to vary while remaining recognizable relatives of that target. The choice of backbone may therefore determine which poorly represented proteins gain useful training examples.

This ability to choose where to add examples remained useful with ESMFold2. The newer model already recovered many folds that the original ESMFold had missed, yet training on the same design library improved predictions for a further subset. The benefit of design therefore persisted even with a model pretrained on a larger collection of natural sequences. For future libraries, this suggests directing more designs toward families with a known scaffold but few sequence examples.

Domain-based training also improved the predicted binding arrangement for some antibody-antigen complexes. In the complexes with large DockQ gains, the accuracy of the individual chains changed little. The partners were placed closer to their experimental positions, allowing the predictions to recover more native contacts. Although the training sequences came from individual domains, some of the residue interactions learned within a protein may also help the model recognize contacts between proteins. This points to a broader use for known complex structures. Just as a domain backbone can guide the design of diverse sequences compatible with one fold, a protein interface could guide the design of sequence pairs compatible with a particular binding arrangement.

Several natural extensions follow from the scope of our current training library. Because the designs were generated from CATH domains, fold recovery currently depends on the presence of a related scaffold in that database. Generating sequences on predicted structure databases or computationally generated backbones could extend this approach to less characterized folds. In addition, although mixing natural sequences and selecting predictions by pLDDT prevented most accuracy drops, a small number of targets still degraded; tuning the training mixture, increasing adapter capacity, or adding the designed sequences during language model pretraining may reduce these cases further. This is further supported by how the number of degraded targets were reduced as the proportion of natural sequences increased, while the number of rescues were mostly maintained (Fig. 4b). Finally, designing sequences on individual domains does not directly capture the relative orientation of multiple domains, making multi-domain assemblies and protein-protein interfaces clear candidates for future design libraries.

Taken together, our work shows how known structures can complement natural sequence collections in training protein language models. As more proteins are sequenced, natural datasets capture a wider range of sequence variation. Structure-conditioned design gives us a choice about where to add further examples. When few known sequences represent a protein family, a related backbone can guide the design of additional sequences for training. In this study, learning from such examples helped a model recognize folds it had previously missed, and the benefit extended to a newer model pretrained on a larger natural sequence collection.

## Methods

### Training sequence design and dataset construction

Training data was derived from the CATH v4.3.0 release^15^. Domains with discontinuous definitions were removed, and for NMR ensembles, the first model was selected. The remaining domain structures were clustered using Foldseek^29^ easy-cluster with a coverage threshold of 1.0 with the default e-value setting of 0.01, retaining the representative structure of each cluster to remove redundancy.

To populate the sequence space around these structural backbones, we designed sequences using LigandMPNN^9^ at a sampling temperature of 0.5 with checkpoint ligandmpnn_v_32_010_25.pt. To provide intermediate sequence distributions between natural and fully redesigned sequences, we applied a progressive partial-redesign strategy. For each cluster representative, a total of 1,024 sequences were generated: 256 sequences at each percent-redesigned (PR) level (25%, 50%, 75%, and 100%). The PR level determined the fraction of residues selected for redesign, while the remaining positions retained their wild-type identities. The redesign mask was independently sampled for every sequence. The complete wild-type sequence for each CATH domain was excluded from the final designed training set.

The designed sequence set was clustered using MMseqs2^22^ easy-cluster (minimum sequence identity: 0.8, coverage: 0.8). At each epoch, we sampled UniRef50 sequences corresponding to 10% of the clustered designed sequence set and mixed them into training to mitigate catastrophic forgetting.

### Target-conditioned sequence design

For each of the EF-Low640 targets, we used LigandMPNN to generate sequences conditioned on the target’s experimental structure. For each of the 105 Docking Benchmark 5.5 (BM5.5)^30^ dimers, we used ProteinMPNN^8^ to jointly redesign both chains in their native complex conformation. Both models used a sampling temperature of 0.5 with checkpoints ligandmpnn_v_32_010_25.pt and proteinmpnn_v_48_020.pt, respectively. We generated 256 sequences at each of the four PR levels described above, yielding 1,024 sequences per monomer or 1,024 paired sequences per dimer.

### ESM-2 training

We fine-tuned ESM-2 3B using Low-Rank Adaptation (LoRA)^19^ with a rank of 16 and an alpha of 1. LoRA adapters were applied to all linear modules within the Transformer blocks^31^, specifically targeting the query, key, value, and output projection matrices of the self-attention mechanism, as well as the dense layers of the feed-forward networks (MLP). With six adapted matrices per Transformer block, 27,371,520 parameters (approximately 0.9% of ESM-2 3B) were trainable in total.

Training was run for two epochs total, using the Adam optimizer^32^ with learning rate set to 1e-4. The model was trained with multiple GPUs distributed with DistributedDataParallel (DDP), with a maximum sequence length of 1,022 residues. We followed the standard masked language modeling (MLM) protocol, selecting 15% of non-special residue tokens. Of these, 80% were masked, 10% were replaced with random residues, and 10% were left unchanged.

### ESMC training

We fine-tuned ESMC^17^ 6B using Low-Rank Adaptation (LoRA) with a rank of 16 and an alpha of 1. LoRA adapters were applied to the query, key, value, and output projections of self-attention, as well as both projections of the SwiGLU^33^ feed-forward network, across all 80 Transformer blocks. This resulted in 59,310,080 trainable parameters (approximately 1% of ESMC 6B), while all pretrained parameters remained frozen. The pretrained weights were stored in bfloat16, whereas trainable adapter parameters were maintained in float32.

Training was performed for two epochs using the Adam optimizer with no weight decay. The peak learning rate was 1e-4, with linear warmup over the first 2,000 updates followed by cosine decay to 1e-5. Gradients were clipped to a maximum norm of 1.0. Training used eight GPUs with DDP and a maximum sequence length of 1,022 residues; longer sequences were truncated to the first 1,022 residues.

We used the same MLM protocol as in ESM-2 training, computing cross-entropy loss only at selected positions and normalizing by the total number of selected tokens across GPUs. The final checkpoint after two epochs was used for downstream evaluation. To obtain ESMFold2-Prime, representations from the fine-tuned ESMC encoder were supplied to the pretrained ESMFold2 model without further training of its structure-prediction components.

### Target-specific adaptation

For each target, we independently initialized ESM-2 3B from pretrained weights and fine-tuned it on that target’s designed sequences for 100 epochs using MLM, rank-16 LoRA, and Adam with a learning rate of 1e-4. For dimers, we joined each chain pair with a 25-glycine linker and excluded linker positions from the loss. A matched control used copies of the native chain pair for the same number of optimization steps, resampling the MLM mask for each sample. We then used each adapted encoder with the unchanged ESMFold folding module to predict the native monomer or dimer, evaluating predictions by TM-score or DockQ^28^, respectively.

### EF-Low640 benchmark

To systematically evaluate single-sequence prediction on difficult targets, we constructed a validation benchmark of globular monomeric proteins poorly modeled by baseline ESMFold. We retrieved all protein chains released in the Protein Data Bank (PDB) up to 24 February 2026, retaining only chains in which at least 40% of residues exhibited a relative solvent accessibility (RSA) below 0.2, as calculated by NACCESS^34^, to select globular proteins.

We predicted structures for this filtered set using pretrained ESMFold and retained only targets yielding a TM-score below 0.5. To remove redundant homologs, the resulting set was clustered using MMseqs2 easy-cluster (minimum sequence identity: 0.5, coverage: 0.8). Targets with detectable similarity to CATH design backbones were retained, and their proximity to these backbones was quantified to examine how prediction gains varied with this relationship. This allowed us to evaluate structure-conditioned sequence design as a means of enriching sequence neighborhoods around established domain-level scaffolds. This yielded 640 proteins in total, of which 336 come before the CATH date cutoff, while 304 afterward.The validation set was not used for checkpoint or recipe selection.

### CAMEO validation set

We retrieved the public CAMEO^26^ six-month set spanning 19 March to 19 September 2026, yielding 4,519 targets. We retained entries with a single protein polymer entity and exactly one polymer chain in every annotated PDB biological assembly. Small-molecule ligands were allowed. We further required that CAMEO classify each target as monomeric and that the supplied experimental reference contain a single protein chain. These criteria yielded 1,375 monomer records. Restricting sequence lengths to 10–822 residues for ESMFold inference left 1,298 target records, representing 809 distinct sequences. We evaluated every distinct sequence, irrespective of baseline prediction accuracy.

### ProteinGym Evaluation

We evaluated pretrained ESM-2 3B and ESMPrime on 2,465,767 variants from 217 deep mutational scanning (DMS) assays in the ProteinGym^25^ substitution benchmark. We scored each substitution by masking its position in the wild-type sequence and subtracting the log probability of the wild-type residue from that of the mutant residue. For variants with multiple substitutions, we summed the independently computed scores. For sequences exceeding the model context length, we used ProteinGym’s position-specific window of up to 1,024 tokens. We computed Spearman’s rank correlation, AUROC, Matthews correlation coefficient, normalized discounted cumulative gain at 10%, and top-10% recall for each assay. Following ProteinGym, we averaged assays within each protein and functional category, averaged proteins within each category, and gave the five categories equal weight in the overall score. We also reported Spearman’s correlation for the 66 stability assays separately.

### ProteinTTT comparison

For each of the EF-Low640 targets, we applied ProteinTTT^16^ independently to pretrained ESM-2 3B and ESMPrime. For ESMPrime, we first merged the trained ESMPrime adapters into the encoder weights. Starting from each encoder, we trained new rank-8 LoRA adapters in the self-attention layers on the target’s native sequence while keeping the ESMFold folding module fixed. We selected 15% of residue positions for MLM and used stochastic gradient descent with a learning rate of 4e-4 and a LoRA scale of 32. Each update accumulated gradients over four batches of four independently masked copies of the sequence. We predicted the structure before adaptation and after each of the 30 updates. For the 10- and 30-step comparisons, we independently selected the structure with the highest mean pLDDT over steps 0–10 and 0–30, respectively. We evaluated the selected structures against the experimental references using TM-score and all-atom lDDT. We retained the higher of the two length-normalized TM-scores. In head-to-head comparisons, we counted a win when one method’s TM-score exceeded the other’s by more than 0.1.

### Sequence support and structural scaffold coverage

From the EF-Low640 validation set, we analyzed all 85 rescued targets, 100 randomly sampled targets with little or no change, and all 21 degraded targets. We also sampled 200 well-predicted PDB controls with baseline ESMFold TM-score > 0.7, matching the length distribution of the validation targets by sampling within length bins.

We searched each native target sequence against UniRef50 and the clustered CATH-designed sequence database separately using MMseqs2. We required alignments to cover at least 80% of the query sequence (-c 0.8, --cov-mode 2) with an e-value of ≤ 1e-10. We constructed a natural-only multiple sequence alignment (MSA) and a combined natural + CATH-design MSA for each target. For the target-specific experiments, we also searched a pooled database of target-conditioned designs using the same settings. However, for each target’s natural + target-specific MSA, we added only sequences generated on that target’s own backbone.

We included the native sequence once in each MSA so that targets with no hits had an Neff of at least 1, and collapsed identical aligned rows. We calculated the effective sequence count as 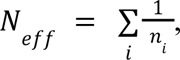 where *n_i_* is the number of rows, including row *i* itself, that share at least 80% sequence identity with row *i*. We calculated pairwise row identity as the number of identical residue pairs divided by the number of columns containing a residue in either row. Sequence weights (1/*n_i_*) were recalculated independently for each MSA. For each target group, we reported the fold change in median Neff as the natural + CATH-design median divided by the natural-only median.

To measure structural scaffold coverage, we segmented each experimental target structure into domains with Chainsaw v3^35^. For each domain, we used Foldseek to identify up to 1,000 candidate CATH backbones, realigned the candidates with TM-align^36^, and retained matches with a TM-score ≥ 0.5 normalized by the query domain length. We took the union of target residues aligned to matching CATH scaffolds across all domains. We divided this count by the full native target sequence length, including unresolved and unassigned residues. We classified targets with coverage ≥ 80% as having extensive scaffold coverage and reported their percentage in each group.

## Code and Data availability

Inference code, LoRA adapter weights, as well as the designed sequence training set are available under https://github.com/CSSB-SNU/esm_prime and its releases.

Per-target benchmark data are provided in CSV format as Supplementary Data 1–4. Supplementary Data 1 contains ESMFold and ESMPrime TM-scores and prediction outcome labels for the 640 EF-Low640 targets, together with natural and design-augmented sequence effective counts (Neff) and CATH scaffold coverage fractions where available. Supplementary Data 2 contains ESMFold2 and ESMFold2-Prime TM-scores for the same 640 targets. Supplementary Data 3 contains ESMFold and ESMPrime TM-scores and mean atom-level pLDDT values for 809 CAMEO monomers. Supplementary Data 4 contains ESMFold2 and ESMFold2-Prime DockQ scores for 87 FoldBench antibody–antigen complexes.

## Acknowledgements

This work was supported by the Institute of Information & communications Technology Planning & Evaluation (IITP) [RS-2023-00220628, RS-2025-02653113] and by the Advanced GPU Utilization Support Program [02-26-01-0152] funded by the Korea government (Ministry of Science and ICT). This work was also supported by the Korea National Institute of Health (KNIH) research project [2024ER230300].

## Extended Data

**Extended Data Figure 1.**
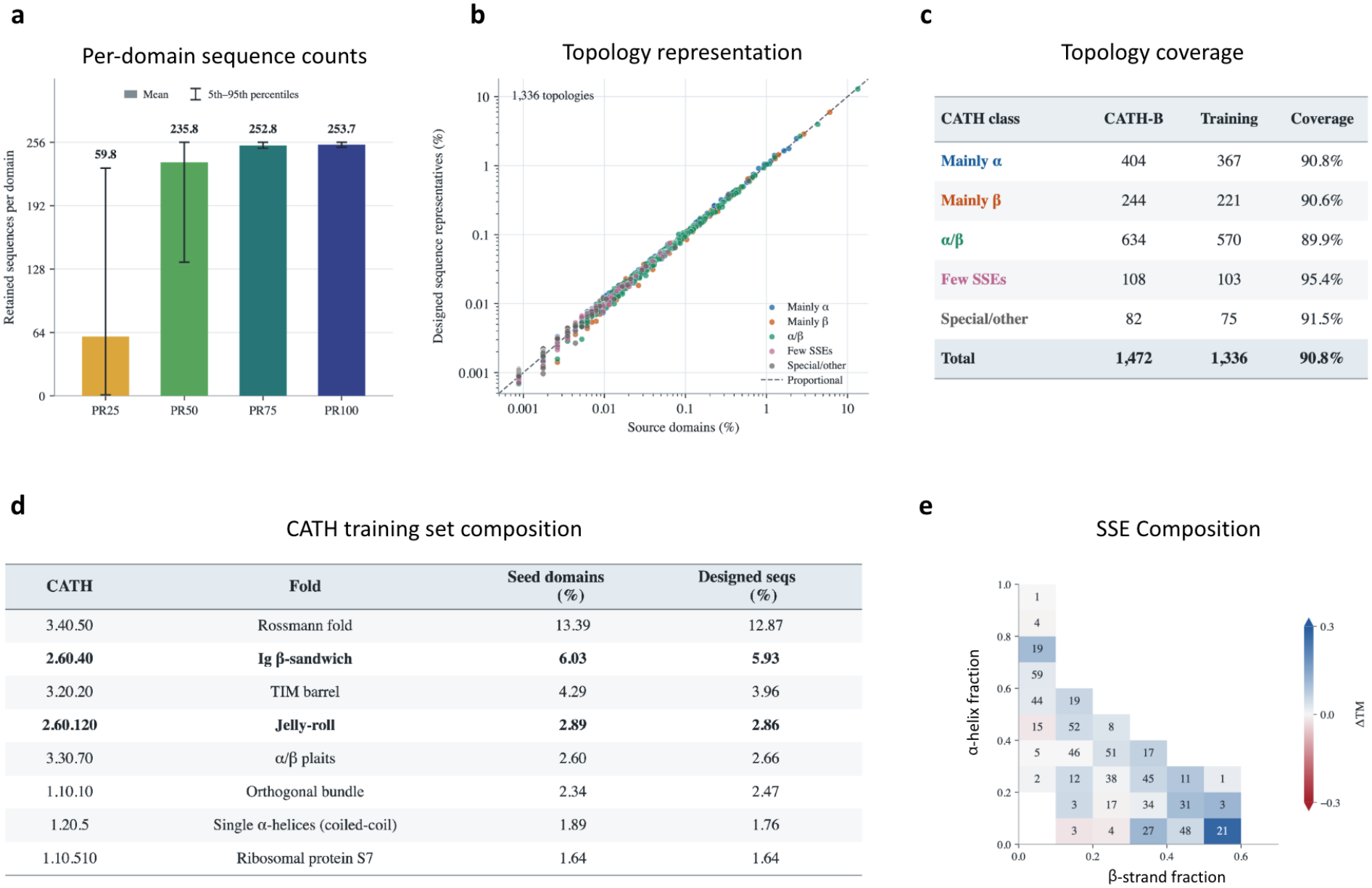
Composition and secondary-structure analysis of the designed training set. **a,** Retained sequence counts per domain across redesign levels (PR25–PR100) after MMseqs clustering from 256 designed sequences per domain; bars show means and error bars indicate the 5th–95th percentiles. **b,** Representation of 1,336 CATH topologies in designed sequence representatives versus source domains, colored by CATH class, with the dashed diagonal marking proportional representation. **c,** CATH-B topology coverage of the designed training set across CATH classes (1,336 of 1,472 topologies; 90.8% overall). **d,** Top eight CATH folds comparing seed domain percentage and designed sequence percentage, with β-dominant folds highlighted in bold. **e,** Mean ΔTM-score relative to baseline ESMFold across secondary-structure composition bins (α-helix versus β-strand fraction) in the PDB validation set, with numbers inside each bin indicating target counts.

**Extended Data Figure 2.**
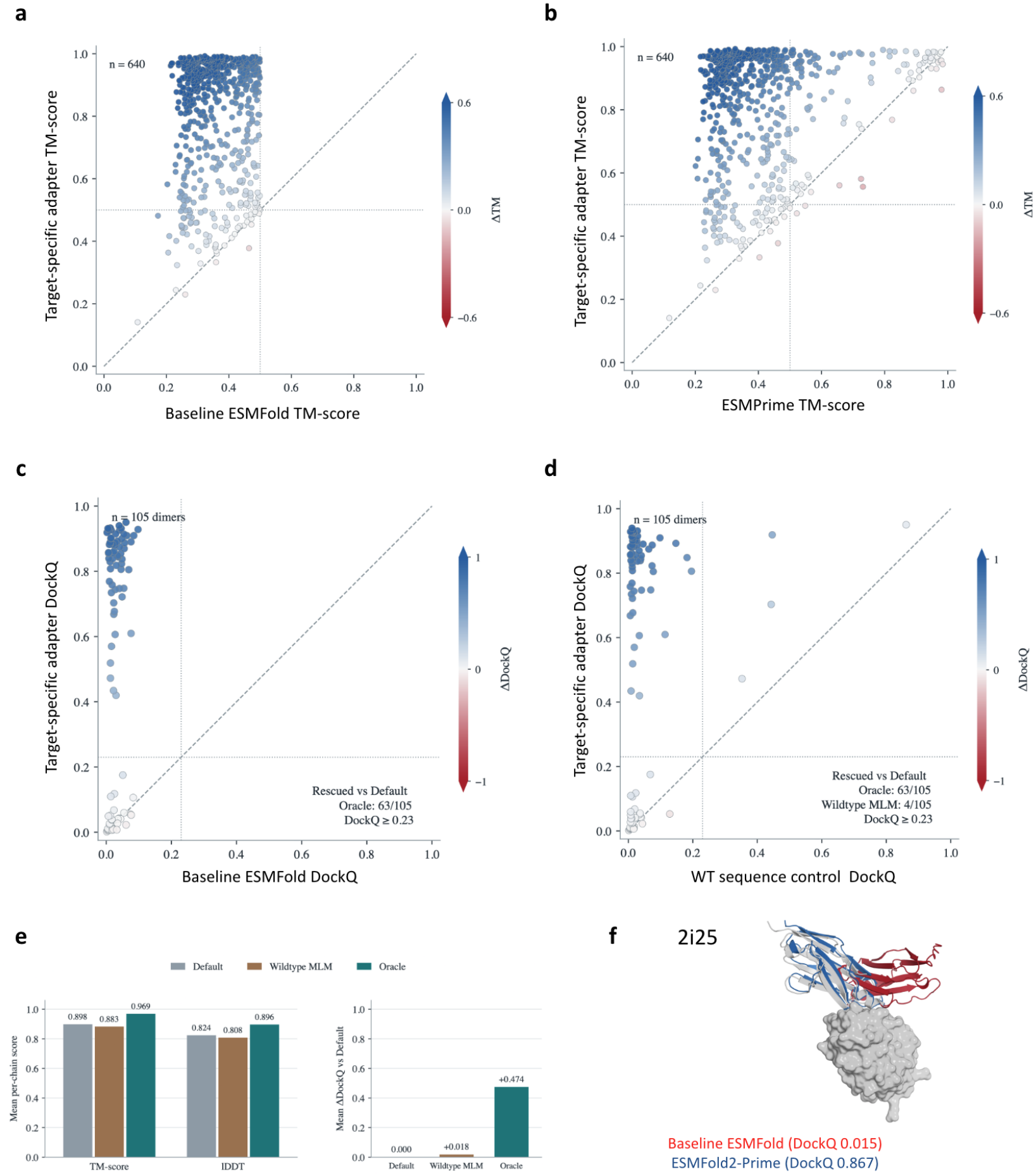
Target-specific adaptation across all EF-Low640 monomers and dimer complexes. **a, b,** Target-specific adapter versus baseline ESMFold (a) and ESMPrime (b) TM-scores across all 640 EF-Low640 targets, colored by ΔTM relative to the x-axis method. Dashed diagonals mark equal TM-scores, and dotted lines indicate a TM-score of 0.5. **c, d,** DockQ scores of target-specific adapters (Oracle) versus baseline ESMFold (Default; c) and adapters trained on the wild-type sequence pair alone (WT sequence control; d) across 105 dimer complexes, colored by ΔDockQ. Dashed diagonals mark equal DockQ scores, and dotted lines indicate the acceptable docking threshold (DockQ = 0.23; 63/105 dimers rescued by Oracle versus 4/105 by Wildtype MLM). **e,** Mean per-chain TM-score and lDDT (left) and mean ΔDockQ relative to Default (right) for Default (gray), Wildtype MLM (brown), and Oracle (teal) across the 105 dimers. **f,** Predicted structures of the 2i25 dimer complex from baseline ESMFold (red, DockQ = 0.015) and ESMFold2-Prime (blue, DockQ = 0.867), superposed on the experimental structure (gray) via one chain (surface).

**Extended Data Table 1.** Zero-shot mutation effect prediction across 217 ProteinGym substitution assays. Comparison of baseline ESM2 and ESMPrime by Spearman correlation (overall and stability subset), AUC, MCC, NDCG, and top recall. Bold values mark the higher score for each metric, with the largest gain across functional categories in stability prediction (0.509 versus 0.594).

| **Metric** | **ESM2** | **ESM Prime** |
|---|---|---|
| Spearman | 0.407 | **0.434** |
| Stability | 0.509 | **0.594** |
| AUC | 0.724 | **0.738** |
| MCC | 0.321 | **0.337** |
| NDCG | 0.755 | **0.764** |
| Top recall | 0.213 | **0.228** |

**Extended Data Figure 3.**
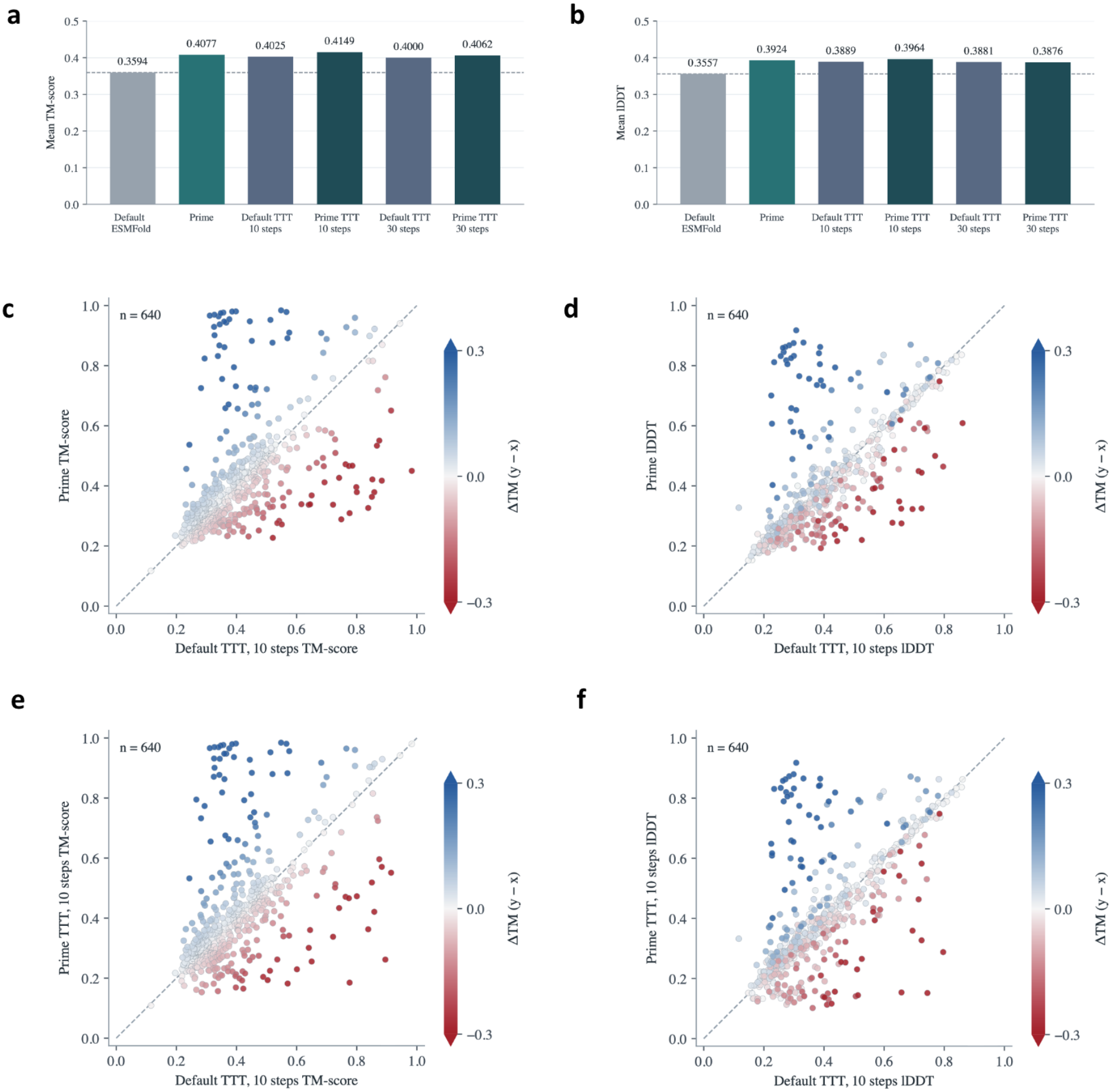
Comparison of ESMPrime and ProteinTTT on EF-Low640. **a, b,** Mean TM-score (a) and mean lDDT (b) across all 640 EF-Low640 targets for baseline ESMFold (Default ESMFold), ESMPrime (Prime), and 10 or 30 steps of ProteinTTT applied to baseline ESMFold (Default TTT) or ESMPrime (Prime TTT), with dashed horizontal lines marking baseline ESMFold performance. **c, d,** Per-target TM-score (c) and lDDT (d) of ESMPrime versus 10-step ProteinTTT on baseline ESMFold across EF-Low640 (n = 640). **e, f,** Per-target TM-score (e) and lDDT (f) of 10-step ProteinTTT applied to ESMPrime versus 10-step ProteinTTT on baseline ESMFold across EF-Low640 (n = 640). In **c–f,** dashed diagonals mark equal scores and color denotes the score difference (y − x).

